# Suppression of responses to IL-25 by secretions of an intestinal nematode

**DOI:** 10.64898/2026.12.04.771321

**Authors:** Jamie Gelly, Danielle J. Smyth, Vivien Shek, Shin Li Chia, Gregor Fisher, Samuele Di Carmine, Florent Colomb, Tania Frangova, Caroline Chauché, Rick M Maizels, Amy F Lloyd, Henry J McSorley

## Abstract

The secretions of parasitic nematodes contain immunomodulatory proteins which inhibit type 2 immune responses designed to damage and eject the parasites. An important cytokine in the anti-parasitic type 2 immune response is IL-25, which activates type 2 innate lymphoid cells (ILC2) and memory Th2 cells, inducing anti-parasite responses. Here, we find that the excretory/secretory products (HES) of the intestinal nematode *Heligmosomoides polygyrus bakeri* (*Hpb*) can abrogate the response to IL-25 stimulation in vitro. We find that this suppressive effect is heat-labile, can act on both mouse and human IL-25, and must be present simultaneously with IL-25 stimulation to have an effect. We hypothesised that a factor in HES binds directly to IL-25, and therefore carried out pull-down mass spectrometry to identify IL-25-binding proteins. In an orthogonal approach, we also fractionated HES by size, using size exclusion chromatography, and charge, using anion exchange chromatography, and identified proteins which correlated with the suppressive effect. Both approaches identified *Hpb* acetylcholinesterase-1 (AChE1) as the most likely protein responsible for IL-25 suppression. Therefore we propose that AChE1 interacts directly with IL-25, blocking responses to the cytokine.

## Introduction

Intestinal nematodes are common pathogens, infecting almost 1 billion people worldwide and causing significant morbidity, as well as causing significant economic damage in livestock farming (Chen et al., 2024). They are highly successful parasites, chronically infecting hosts, often without evidence of the development of immunity to natural infections (Hotez et al., 2004). They achieve these outcomes through the release of a variety of soluble immunomodulatory factors which can suppress host immune responses against them (Maizels et al., 2018), preventing immune-mediated ejection.

The host immune response against intestinal nematodes is dominated by the type 2 arm of immunity, mediated by lymphocytes such as type 2 innate lymphoid cells (ILC2) and Th2 cells, humoral immune responses including IgE production, and type 2 effector cells such as eosinophils (Queiroz-Glauss and Gazzinelli-Guimaraes, 2026). These immune responses can be initiated by epithelial alarmin cytokines such as IL-25 and IL-33, which activate ILC2s, causing them to release type 2 effector cytokines such as IL-5 and IL-13 (McSorley and Hodge, 2025). These in turn can polarise CD4+ T cell responses towards Th2 differentiation, further amplifying the anthelminthic response and giving rise to immunological memory (Oliphant et al., 2014).

The alarmin cytokines IL-25 and IL-33 have received extensive attention in recent years as potent signals for the development of type 2 immune responses (McSorley and Hodge, 2025). In particular, IL-25 is a critical initiator of type 2 immunity at mucosal surfaces (Cociancic et al., 2026; Stanbery et al., 2026). It is produced almost exclusively by tuft cells, specialised chemosensory epithelial cells which detect pathogen metabolites and release IL-25 to initiate a type 2 immune response (Gerbe et al., 2016; von Moltke et al., 2016). In turn, type 2 cytokines such as IL-13 can act on the epithelium to induce differentiation and expansion of tuft cells, further amplifying the response (von Moltke et al., 2016; Leyva-Castillo et al., 2019). IL-25, also known as IL17E, is an IL-17 family cytokine and binds to a heteromeric receptor consisting of IL-17RA and IL-17RB, inducing signalling and downstream cellular responses (Wilson et al., 2022).

Multiple immunomodulatory proteins have been identified from the mouse-infective model intestinal nematode *Heligmosomoides polygyrus bakeri* (*Hpb*), including ARI which binds IL-33 (Osbourn et al., 2017), BARI which binds and blocks the IL-33 receptor ST2 (Vacca et al., 2020), BoRB which binds the antimicrobial protein RELMβ (Shek et al., 2026), and TGM which bind the TGF-β receptor (Johnston et al., 2017). Here, we investigated whether the excretory/secretory products of this parasite (HES) could also block the IL-25 pathway.

## Results

### HES suppresses IL-25-mediated responses

To investigate whether HES interfered with IL-25 signalling, we utilised the HEKBlue IL-17C assay, which releases alkaline phosphatase on NF-κB signalling downstream of IL-17RA+IL17RB ligation. We found that HES was able to suppress mouse IL-25 signalling in a dose-dependent manner, and that this activity was reduced on heat-treatment of HES, indicating that it is likely to be mediated by a heat-labile protein (**Fig 1A**). To ensure that this effect was not due to toxicity to the assay cells, or a non-specific effect on the secreted alkaline phosphatase enzyme, we also treated the IL-17C HEKBlue with IL-1β (which the cells also respond to via endogenous receptors) or IL-17A, but HES was incapable of blocking the response to these other stimuli (**Fig 1B-C**), indicating that effects are specific to IL-25.

**Figure 1:**
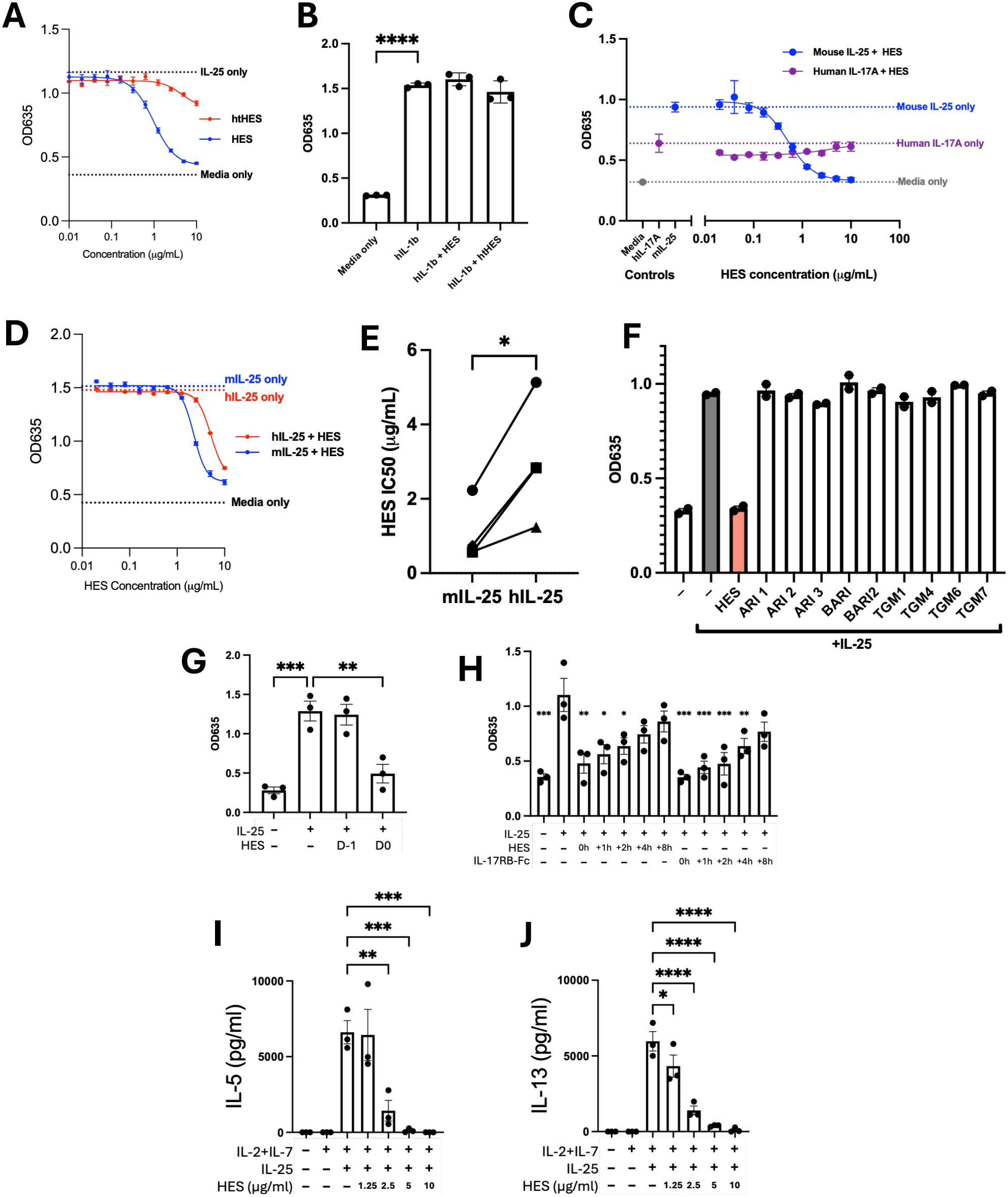
HES suppresses responses to IL-25. A titration of HES or heat-treated HES (95°C, 20 min) was added to IL17C HEKBlue cells stimulated with murine IL-25 (**A**), IL1β (**B**), or human IL-17A (**C**). HES was also titrated against murine or human IL-25 in the same assay (**D**), and IC50 values calculated for 4 experimental repeats (**E**). HES (10 μg/ml) or recombinant purified ARI, BARI or TGM proteins (all at 100 ng/ml) were assessed for suppression of IL-25 responses in the IL17C HEKBlue assay (**F**). In the HEKBlue IL17C assay, HES was added either 1 day prior, or simultaneously with IL-25 (**G**) or over a timecourse after IL-25 addition (all statistical comparisons are to IL-25 control) (**H**). A titration of HES was also added to murine primary bone marrow cells, stimulated with IL-2, IL-7 and IL-25 as indicated. IL-5 (**I**) and IL-13 (**J**) responses were detected by ELISA. Standard error of mean is shown in all figures. Technical replicates shown in **A-F**, mean signals for 3 experimental repeats shown in **G-H**, while biological replicates (individual mice) shown in **I-J**. Data in **A** and **D-J** representative of at least 2 experimental repeats. To compare 3 or more groups, data was analysed by one-way ANOVA, with Dunnet’s multiple comparisons test comparing all groups to positive control. Data in **E** is analysed by paired t test. Differences are not significant unless indicated. **** = p<0.0001, *** = p<0.001, ** = p<0.01, * = p<0.05.

To further investigate this activity, we compared the suppressive effects of HES on mouse or human recombinant IL-25. While HES was capable of suppressing responses to both species’ IL-25 (**Fig 1D**), it showed a significantly lower IC50 against mouse IL-25 (**Fig 1E**), indicating that the suppressive effects of HES are most effective against the mouse cytokine.

As multiple HES immunomodulators have previously been described by our group and others (Maizels et al., 2018), we then assessed whether purified recombinant forms of the ARI, BARI or TGM families were capable of replicating the IL-25-suppressive effect of HES. However, all recombinant proteins were inactive in this assay (**Fig 1F**), indicating that a novel HES protein is responsible for IL-25 suppression.

We then investigated the timing of the HES suppressive effect, first applying HES to HEKBlue IL-17C cells 24 h prior to IL-25, washing HES off cells prior to stimulation. Here we found that HES pre-treatment did not suppress responses to IL-25, HES could only suppress responses when added simultaneously with the cytokine (**Fig 1G**). Further, we treated HEKBlue IL-17C cells with IL-25 and added HES to cultures after 1 to 8 h of stimulation. Here, we compared the suppressive effect of HES to that of IL-17RB-Fc, a soluble form of the cognate subunit of the IL-25 receptor and an effective antagonist of the cytokine. Here we found that both HES and IL7RB-Fc were capable of suppressing responses to IL-25 for at least 2 h after cytokine stimulation, with a similar timecourse of effects (**Fig 1H**).

As HEKBlue IL-17C cells are based on human HEK293 cells transgenically expressing the human IL-25 receptor, we wanted to ensure that these findings also applied to murine cells and IL-25 responses. We therefore stimulated primary murine bone marrow with IL-2 and IL-7 (to support ILC2 differentiation and survival) and IL-25 (to activate ILC2s), in a similar assay to our previous work with IL-33-mediated ILC2 activation (Colomb et al., 2024a; Colomb et al., 2024b). HES was also capable of suppressing responses in this system, reducing IL-5 and IL-13 released in response to IL-25 in a dose-dependent manner (**Fig 1I-J**).

Altogether, this data indicates that HES contains a suppressive factor, likely a protein, which blocks IL-25 signalling. The findings that HES was incapable of suppressing responses to closely related IL-17 family cytokines (which signal via shared receptor subunits and signalling pathways) led to our hypothesis that a HES protein binds directly to the IL-25 cytokine, blocking activation of its receptor.

### Fractionation and mass spectrometry to identify candidate HES proteins

Fractionation of HES by size exclusion chromatography (SEC) and anion exchange was previously used to identify ARI (Osbourn et al., 2017), BARI (Vacca et al., 2020) and TGM (Johnston et al., 2017). We took the same approach here, first using the same set of SEC fractions as used in these previous studies and screening these for IL-25 suppression activity in the mouse bone marrow IL-25-stimulated ILC2 assay (**Fig 1I-J**). We found that IL-25 suppression peaked in SEC fractions 10 and 11, showing ablation of IL-25-stimulated IL-5 and IL-13 release (**Fig 2A-B**). Each of the HES SEC fractions had previously undergone data-dependent acquisition (DDA) mass spectrometry (Johnston et al., 2017; Osbourn et al., 2017; Vacca et al., 2020), and so this dataset was reanalysed to identify proteins which could be detected in fractions 10 and 11, but were not detected in inactive fractions 3-8 and 13-19, shortlisting 19 proteins.

**Figure 2:**
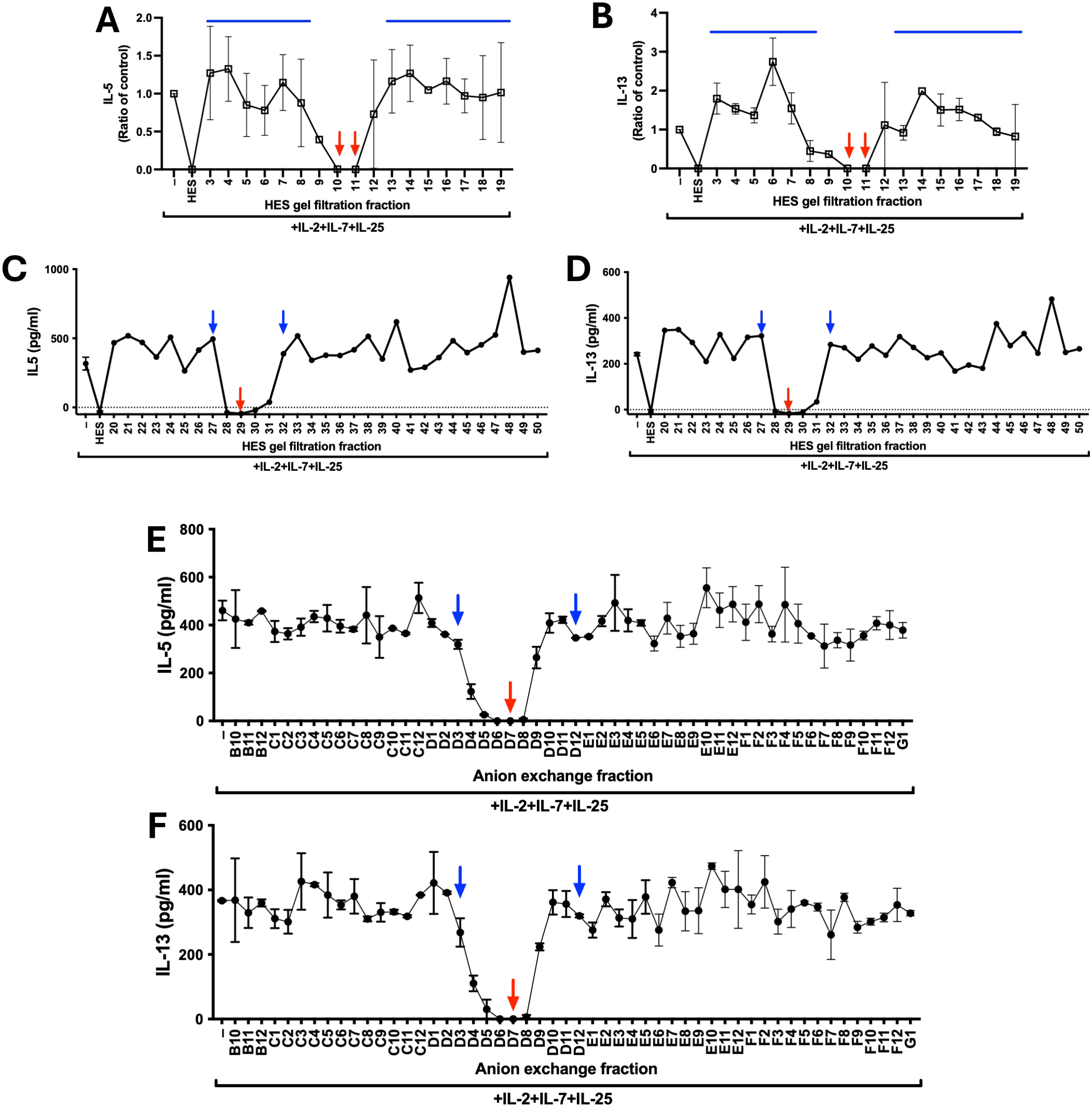
HES fractionation used to identify candidate IL-25 suppressors. Fractions of HES separated by gel filtration (**A-D**) or anion exchange (**E-F**) chromatography were added to murine primary bone marrow cells, stimulated with IL-2, IL-7 and IL-25, responses were measured by ELISA of supernatants for IL-5 (**A, C, E**) and IL-13 (**B, D, F**). Standard error of mean is shown in all figures. Data in **A-B** is pooled from 2 experimental repeats, showing mean ratio of control (IL-2+IL-7+IL-25) levels. Data in **C-F** is representative of at least 2 experimental repeats, and shows mean plus error of 2 technical replicates.

SEC fractionation of HES was then repeated, fractionating into 0.5 ml (rather than 1ml, as previously) fractions to attempt to improve resolution. Here, IL-25 suppression peaked between fractions 28-31 (**Fig 2C-D**), therefore data-independent acquisition (DIA) mass spectrometry was used to identify proteins in the active fraction 29, and the nearby inactive fractions 27 and 32. Proteins were then shortlisted which showed higher intensity in fraction 29 than 27 or 32, giving a shortlist of 91 candidate proteins, 9 of which overlapped with the previous gel filtration approach.

Finally, anion exchange was used to fractionate HES, and fractions were again tested for activity. A clear peak of suppression could be seen at fractions D4 to D8 (**Fig 2 E-F**), therefore DIA mass spectrometry was carried out to identify proteins which had higher intensities in the active fraction D7 compared to nearby inactive fractions D3 and D12. A shortlist of 221 proteins were identified with intensities higher in D7 than D3 or D12.

Finally, all 3 approaches were cross-referenced, identifying a single protein which correlated with IL-25 suppression in all 3 experiments (**Fig 3A** and **Supplementary table 1**): Hp_I12803_IG04747_L2174. The profiles of this protein in the first (SEC 1), and second (SEC 2) size exclusion chromatography fractionation experiments, and the anion exchange fractionation experiment confirm that its profile correlates with suppression (**Fig 3B-D**).

**Figure 3:**
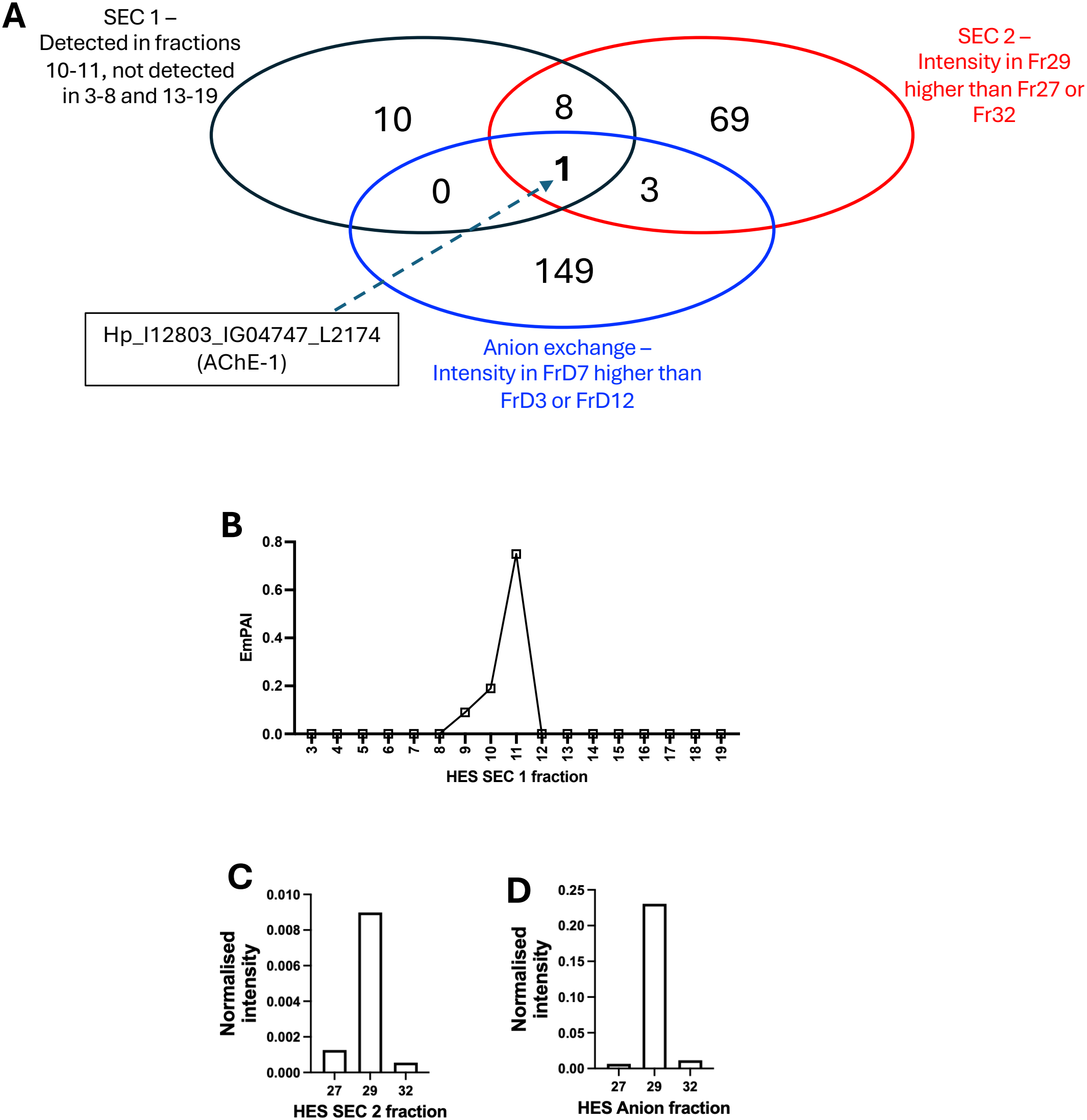
HpAChE1 identified by fractionation as the top candidate for an IL-25-suppressive protein. Venn diagram of proteins identified by mass spectrometry in 2 size fractionation and charge fractionation separations, identifying HpAChE1 (Hp_I12803_IG04747_L2174) (**A**). Exponentially Modified Protein Abundance Index values for AChE1 in each SEC1 fraction (**B**). Normalised intensity of AChE1 in positive and negative SEC 2 (**C**) and anion exchange fractions (**D**).

Therefore, Hp_I12803_IG04747_L2174 was selected as our most likely candidate for IL-25 suppression. The Hp_I12803_IG04747_L2174 protein has been identified previously in HES (Hewitson et al., 2011), and identified as acetylcholinesterase-1 (AChE1).

### Pull-down mass spectrometry for IL-25-binding proteins

Our data showing that HES IL-25 suppression was specific to IL-25 stimulation, and could not be replicated with other IL-17-family cytokines (**Fig 1B-C**), and that a timecourse of treatment by HES replicated that seen with the IL-25-binding antagonist IL-17RB-Fc (**Fig 1H**) led us to hypothesise that a HES protein was binding directly to IL-25 to mediate its effects. Therefore, we also carried out experiments to identify an IL-25-binding protein in HES. IL-25 was cloned into an expression vector carrying an N-terminal BirA recognition site (to allow site-specific biotinylation) followed by a TEV protease cleavage site, and was expressed in biotinylated form in Expi293 mammalian cells. This protein was then bound to streptavidin magnetic beads, and used to pull down interacting proteins in HES. TEV cleavage was used to elute IL-25 plus binding partners, which were then identified by DIA mass spectrometry. Unbound HES material (not bound on IL-25-coated beads) was also analysed by DIA mass spectrometry to identify proteins which had been depleted from HES. Control pull-downs were carried out with ST2, expressed, biotinylated and attached to beads in the same way – here we hypothesised that HpBARI (a known protein in HES which binds with high affinity to ST2 (Vacca et al., 2020)) would be identified, and was used as an internal control (**Fig 4A**). Control pull-downs of IL-25 or ST2 in the absence of HES were used to exclude false positives.

**Figure 4:**
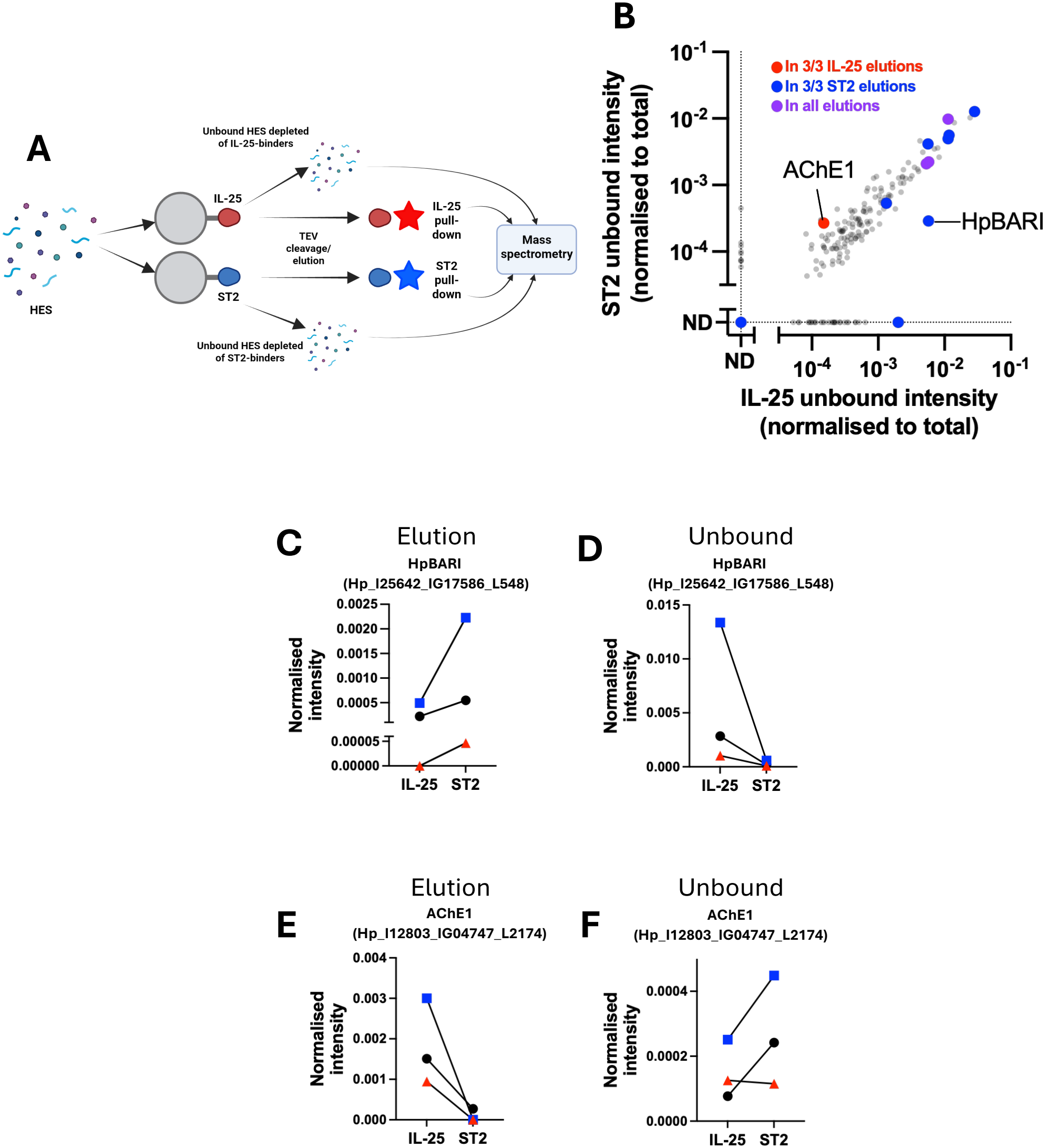
Pull-down mass spectrometry identifies AChE1 as an IL-25-binding protein. Diagram of pull-down experiments, showing HES pull-down on monobiotinylated IL-25 or ST2-coated streptavidin beads, with mass spectrometry used to identify HES proteins in unbound material, and TEV cleaved eluted material (**A**). Plot of mean normalised intensities of all HES proteins identified in unbound material - points shifted towards the bottom-right are depleted in ST2 pull-downs, those moved to top-left are depleted in IL-25 pull-downs. Proteins identified in all (3/3) ST2 pull-down elutions shown in blue, protein identified in all (3/3) IL-25 elutions shown in red, proteins identified in all ST2 and IL-25 pulldowns shown in purple. ND = not detected (**B**). Normalised intensity values for HpBARI (**C, D**) and AChE1 (**E-F**), showing intensities in IL-25 versus ST2 elutions (**C, E**) or unbound material (**D, F**), showing 3 independent HES batches as different symbols.

After false positives (identified in conditions without HES) were excluded, 244 *Hpb* proteins were identified, the large majority of which were in the unbound HES material. Therefore, to assess which proteins had been depleted from HES by IL-25 or ST2-coated beads, each protein’s average intensity (over 3 HES replicates, from different HES batches) was correlated between the IL-25 or ST2 pull-down unbound material (**Fig 4B**). Proteins identified in all 3 IL-25 or ST2 pull-down elution samples were then mapped onto this correlation.

In ST2 pull-downs, one protein was clearly depleted from HES and present in all 3 ST2 pull-down elution replicates: Hp_I25642_IG17586_L548, which is the transcript which encodes HpBARI (Vacca et al., 2020). HpBARI showed increased intensities in materials eluted from ST2 pull-downs (as compared to IL-25 pull-downs) and was depleted from HES unbound material by ST2-coated beads (**Fig 4C-D** and **Supplementary Table 1**). Therefore, as expected, HpBARI is present in HES and binds to ST2 in this assay.

In IL-25 pull-downs, AChE1 (Hp_I12803_IG04747_L2174) showed increased intensities in the IL-25 pulldown (compared to ST2 pulldown) in all 3 replicates, while 2 out of 3 replicates showed a depletion of the protein from the unbound HES material (**Fig 4E-F**, **Supplementary Figure 1**).

Combining the fractionation and pull-down approaches, we propose that AChE1 is very likely to be the IL-25-suppressive protein from *Hpb*. Therefore we hypothesise that a *Hpb* secreted acetylcholinesterase enzyme has evolved to bind IL-25 and block signalling.

## Discussion

Here, we show that the excretory-secretory products of the model intestinal nematode *Hpb* can ablate responses to IL-25. HES suppresses IL-25 responses in a specific manner, with no effect on other IL-17 family cytokines. The effect is consistent with a protein in HES which binds to the cytokine and prevents interactions with its receptor. We used a combination of fractionation and pull-down assays, along with mass spectrometry identification, to shortlist likely candidate proteins. Here, we present strong evidence that the *Hpb* AChE1 protein mediates IL-25 suppression, through direct interactions with the cytokine.

The IL-25 pathway is important in the ejection of intestinal nematodes, and IL-25 or IL-25-receptor deficient mice are more susceptible to infections with *Nippostrongylus brasiliensis* (Zhao et al., 2010; Mearns et al., 2014), *Trichuris muris* (Owyang et al., 2006), *Trichinella spiralis* (Angkasekwinai et al., 2017) and *Heligmosomoides polygyrus bakeri* (Pei et al., 2016; Smith et al., 2018; Stanbery et al., 2026). Therefore, this cytokine pathway would be a logical target for parasite immunomodulation. IL-25, similarly to IL-33, primarily acts on ILC2s, activating them and causing cytokine secretion (McSorley and Hodge, 2025). We previously identified the ARI protein from *Hpb* which binds directly to IL-33 and blocks its activity (Osbourn et al., 2017), and here characterise a similar activity on IL-25.

It is intriguing that the putative IL-25-suppressor from *Hpb* is a acetylcholinesterase protein, as secreted parasite acetylcholinesterases have been previously shown to have immunomodulatory activity through their enzymatic function (Roberts et al., 2022). Acetylcholine released from IL-25-positive tuft cells induces fluid secretion from epithelial cells, as part of the “weep and sweep” response which clears intestinal nematodes (Billipp et al., 2024; Ndjim et al., 2024), and parasitic nematodes may have evolved to secrete acetylcholinesterases to degrade extracellular acetylcholine, suppressing this pathway. In HES, at least 3 AChE proteins can be identified (Hewitson et al., 2011), therefore it may be that AChE1 has evolved to have a new activity against this acetylcholine – IL-25 – tuft cell axis. Although AChE2 and AChE3 can be readily detected in HES (Hewitson et al., 2013), these proteins were not pulled down on IL-25.

In conclusion, here we have identified a further immunomodulatory function of an intestinal nematode, in suppressing IL-25 responses. Although a candidate protein, AChE1, was identified through two orthogonal techniques, it was not active in recombinant form. Therefore we hypothesise that protein folding or post-translational modifications are required for activity, mediating either AChE1-IL-25 binding, or steric hinderance of the interaction between the AChE1-IL-25 complex and its receptor. Further studies will investigate this possibility.

## Methods

### HES production

The *Heligmosomoides polygyrus bakeri* (*Hpb*) lifecycle was maintained, and excretory/secretory products (HES) collected as previously described (Johnston et al., 2015). Briefly, *Hpb* adult parasites were retrieved from the intestines of F1 (C57BL/6 x CBA) mice infected 14 days previously, and cultured at 37°C, 5% CO2 in RPMI 1640 containing 1.2% glucose, 5 U/ml penicillin, 5 mg/ml streptomycin, 2 mM L-glutamine and 1% gentamycin. The first 24 h supernatant was discarded, and then medium was collected and refreshed twice per week for 3 weeks. Collected supernatant was concentrated over a 5 kDa cut-off vivaspin centrifugal concentrator (Merck), dialysed to PBS, filter sterilised through a 0.2 µm filter, and protein concentration measured at A280 nm.

HES fractions and proteomic data in Figure 2A+B (“SEC 1”) were described in previous studies (Johnston et al., 2017; Osbourn et al., 2017; Vacca et al., 2020) and were analysed by Data Dependent Acquisition (DDA), using Mascot software. For fractionation, a Superdex 200 10/300 GL column was used for both size fractionation experiments, to give 25 x 1 ml fractions (“SEC 1”) or 50 x 0.5 ml fractions (“SEC 2”) each from approximately 1 mg of starting material. A MonoQ 5/50 GL 1 ml column was used for anion exchange fractionation, with a 40 column-volume gradient from 20 mM TrisHCl pH 8 to a maximum of 30% elution buffer (20 mM TrisHCl + 1 M NaCl pH 8) to obtain 1 ml charge fractions. In each case, 1 µL of each fraction was added to cultures to assess IL-25 suppressive activity.

### Protein Expression

ARI, BARI, TGM, IL-25 and ST2 proteins were expressed in mammalian Expi293 PRO (Thermo Fisher) cells as previously described (Shek et al., 2026), using Expifectamine (Thermo Fisher) transfection of plasmid vectors encoding each protein, following manufacturer’s instructions. Each were expressed in a pSecTAG2 vector (Thermo Fisher), with C-terminal myc and 6His tags (ARIs, TGMs) Nterminal 6His and myc tags (BARIs), or Nterminal 6His and rat CD4d3+4 tags, and BirA recognition and TEV cleavage sites (IL-25 and ST2). Where monobiotinylated protein was required (IL-25 and ST2 proteins), a plasmid encoding BirA was co-transfected, and Biotin (100 µM) was added to the cultures (Shek et al., 2026). Proteins were purified where required using nickel affinity chromatography, with HisTRAP excel and HiTrap chelating HP columns (Merck), eluting bound proteins over an imidazole gradient. Fractions containing purified protein were pooled, dialysed into PBS, and sterile filtered. Protein concentration was determined by absorbance at 280 nm, adjusting to each protein’s extinction coefficient.

### HEK-blue IL-17C reporter cells

Cells were maintained according to the manufacturer’s guidance, with minor adjustments. Briefly, HEK-Blue IL-17C cells (Invivogen) were cultured in DMEM GlutaMAX media supplemented with 10% foetal calf serum (FCS), 1% penicillin/streptomycin, and 1X HEK-blue selection reagent (Invivogen). Cells were routinely passaged to maintain healthy cell growth upon reaching 70–80% confluence, by trypsinisation and gently tapping the culture flask to detach cells.

HEK-Blue IL-17C cells were used for an IL-25 and IL-17A reporter assay following the manufacturer’s protocol, with minor adjustments. Briefly, 180 µL of a cell suspension at 2.8×10^5^ cells/mL was seeded into individual wells of a 96-well flat-bottom plate to achieve 50,000 cells per well. Depending on the experiment, cells were treated with 10 µL of recombinant mouse IL-25 (Biolegend) human IL-25 (ThermoFisher) or human IL-17A (Biolegend), all diluted in culture media to achieve a final concentration of 10 ng/mL, or human IL-1β (Biolegend) at 1 ng/mL final concentration.

Cultures were brought to a final volume of 200 µL per well by adding either 10 µL of culture media or in co-treatment wells 10 µL of HES or various recombinantly expressed and purified immunomodulators from HES (such as HpARI, HpBARI, and HpTGM), diluted in culture media to get final concentrations ranging from 0.01 to 10 µg/mL, or 10 µL of IL-17RB-Fc to get a final concentration of 1 µg/mL. Cultures were incubated overnight at 37°C with 5% CO₂. Following incubation, 20 µL of culture supernatant was mixed with 180 µL of QUANTI-Blue reagent (Invivogen) in a fresh 96-well plate and incubated at 37°C for 90 minutes. Absorbance was measured at 635 nm using a CLARIOstar plate reader (BMG LabTech) at 37°C.

### Bone marrow-derived ILC2 cultures

Mouse bone marrow was extracted from the hind legs (tibia and femur) of C57BL/6 mice. Red blood cells were lysed with 2 mL of ACK lysing buffer (Gibco) per leg for 5 minutes at room temperature. Following lysis, cells were washed and resuspended in GlutaMAX RPMI media (Gibco) supplemented with 10% FCS and 1% penicillin/streptomycin, for culture. Cells were cultured at 5×10^5^ cells/well in a 96-well round-bottom tissue culture plate. To drive ILC2 survival and proliferation, recombinant mouse IL-2 and IL-7 (Biolegend) were added at a final concentration of 10 ng/mL. To activate the ILC2s, cells were stimulated with either recombinant human or mouse IL-25 (Biolegend) at a final concentration of 10 ng/mL. Finally, a serial dilution of HES was added to co-treatment wells at concentrations indicated, or 1 µL of HES gel filtration or anion exchange fractions. Cultures (total 200 µL volume) were incubated for 5 days at 37°C with 5% CO₂. Following the 5-day incubation period, plates were centrifuged at 300 g for 5 minutes at room temperature. The culture supernatants were harvested for subsequent ELISA analysis, while in some cases cells were stained for flow cytometry.

### Cytokine ELISA

To quantify the production of IL-5 and IL-13, bone marrow-derived ILC2 culture supernatants were analysed using mouse IL-5 and mouse IL-13 ELISA kits (Invitrogen) following the manufacturer’s protocol. Following development, absorbance was measured using a plate reader by subtracting the reading at 570 nm from the primary reading at 450 nm. IL-5 and IL-13 concentrations were interpolated from a standard curve generated from serial dilutions of recombinant mouse IL-5 and IL-13 standards. Curves were modelled using four-parameter logistic (4PL) regression analysis.

### Pull-down experiments using streptavidin-coated magnetic beads

Affinity pull-down assays were performed using DynaBeads M280 streptavidin-coated magnetic beads (ThermoFisher) to capture biotinylated bait proteins and investigate bait binding partners. For each experimental group, a 25 µL aliquot of the magnetic bead suspension was washed three times in PBS supplemented with 0.01% Tween 20 (PBST) prior to use to remove the storage solution.

Following the initial wash steps, 450 µL of a 1:25 dilution of biotinylated IL-25 or ST2 protein supernatant in PBS was added to the beads, and incubated on a rotator at room temperature for 30 minutes. Following incubation, the samples were placed on a magnetic rack for 3 minutes to separate the beads, and the supernatant containing any unbound bait protein was discarded. Bead-biotinylated protein complexes were washed five times with 1 mL of PBST and three times with 1mL PBS.

The bead-protein complexes were treated with 100 µL PBS containing 10 µg of HES and incubated for 30 minutes at room temperature on an orbital shaker. Separate batches of HES were used for the three independent replicates of these pull-downs. Following incubation, the samples were placed on a magnetic rack for 3 minutes, the supernatant containing unbound HES material was collected, and bead complexes were washed 5 times with PBST, and 3 times with PBS. Recombinant TEV protease (MRC PPU reagents and services, Life Sciences building, University of Dundee) was diluted 1:100 in PBS, and 20 µL was added directly to each bead pellet to cleave recombinant proteins and their binding partners from the beads. The samples were incubated on an orbital shaker at room temperature overnight. Following incubation, the tubes were placed on a magnetic rack for 3 minutes to separate the beads and collect the supernatant containing the cleaved, untagged IL-25 or ST2 protein and HES binding partners.

### Mass spectrometry sample preparation

Fractions from SEC 2 and anion exchange fractionation, as well as pull-down samples for mass spectrometry analysis were prepared using a S-Trap (suspension-trapping) protocol. All dilutions were performed using MS-grade water.

Samples were initially mixed with sodium dodecyl sulphate (SDS, 5% final concentration) and triethylammonium bicarbonate (TEAB, Thermo Fisher, 50 mM final concentration) and mixed on an orbital shaker at 1000 RPM for 5 minutes at room temperature. Following mixing, samples were incubated on a thermomixer at 95°C with 500 RPM for 5 minutes to denature proteins and subsequently incubated again on the orbital shaker for another 5 minutes at room temperature at 1000 RPM. To digest contaminating nucleic acids, 1 µL of a 1:10 dilution of benzonase (Millipore) was added to each sample and incubated at 37°C for 15 minutes.

Protein reduction was performed by adding tris(2-carboxyethyl)phosphine (TCEP, Thermo Fisher) to a final concentration of 10 mM, followed by incubation at 60°C for 30 minutes. Protein alkylation was next performed by adding iodoacetamide (IAA, Sigma) at a final concentration of 20 µM, and samples were incubated in the dark at room temperature for 30 minutes. The samples were then acidified by adding a 1:10 dilution of 12% phosphoric acid and vortexed to mix.

Samples were then subject to sequential binding and washing steps using S-Trap MICRO spin columns (Protifi). S-Trap binding buffer (90% methanol,100 mM TEAB, pH 7.1) was added to each acidified sample at a 1:7 sample:buffer ratio and mixed by vortexing.

Samples were loaded onto the MICRO spin columns in 150 µL aliquots and centrifuged at 4000 g for 30 seconds at room temperature to allow the sample to bind to the columns.

This process was repeated until the entire sample volume had passed through the column. Columns were then washed twice with 150 µL of S-Trap binding buffer by centrifugation as detailed previously.

To digest the samples, 125 µL of digest buffer (50 mM ammonium bicarbonate, Sigma) containing 30 ng of MS-grade trypsin (Promega) was added directly onto each column matrix and incubated at 47°C for 90 minutes. Digested samples were eluted off the columns first by the addition of 80 µL of digest buffer followed by centrifugation at 1000 g for 1 minute. Next, 80 µL of 0.2% formic acid was added followed by centrifugation at 1000 g for 1 minute. Finally, 80 µL of 50% acetonitrile (Thermo Fisher) supplemented with 0.2% formic acid was added followed by centrifugation at 4000 g for 1 minute.

The digested samples were collected as flowthrough and dried completely overnight using a vacuum (SpeedVac). The dried peptides were submitted to the MRC Protein Phosphorylation and Ubiquitylation (PPU) proteomics facility at the University of Dundee for mass spectrometry analysis on an Orbitrap Astral (Thermo Fisher) by data Independent Acquisition (DIA).

### H. polygyrus bakeri genomic and proteomic data

Raw proteomic data files were processed using Spectronaut (Biognosys, v20). Peptide sequences were searched against the *Mus musculus* and *H. polygyrus bakeri* protein databases, as described previously (Osbourn et al., 2017) to identify candidate Hpb-derived IL-25 binding partners. *H. polygyrus bakeri* transcriptome used for protein identifications is available at doi: 10.6084/m9.figshare.35217652. Websites such as InterProScan, SignalP 6.0, and BLASTp were used to search candidates’ amino acid sequences against the National Centre for Biotechnology Information (NCBI) clustered non-redundant (ClusteredNR) protein database for investigation into the candidate proteins profiles. Protein intensities were calculated and normalised to the total protein intensity per sample by dividing the intensity of each protein by the summed intensity of all proteins within the corresponding sample..

### Statistics

All data was analysed using Prism 11 (Graphpad). Statistical tests used are detailed in figure legends. All error bars show standard error of mean.

## Acknowledgements

This work was funded by a Wellcome Investigator award (221914/Z/20/Z), and Lung Foundation Netherlands (LongFonds) through the Accelerate consortium ‘A World Without Asthma’ to H.J.M.. Figure 4A was created in BioRender. Mcsorley, H. (2027) https://BioRender.com/85692od. For the purpose of open access, the author has applied a Creative Commons Attribution (CC BY) license to any Author Accepted Manuscript version arising from this submission.

---

**Supplementary Figure 1:**
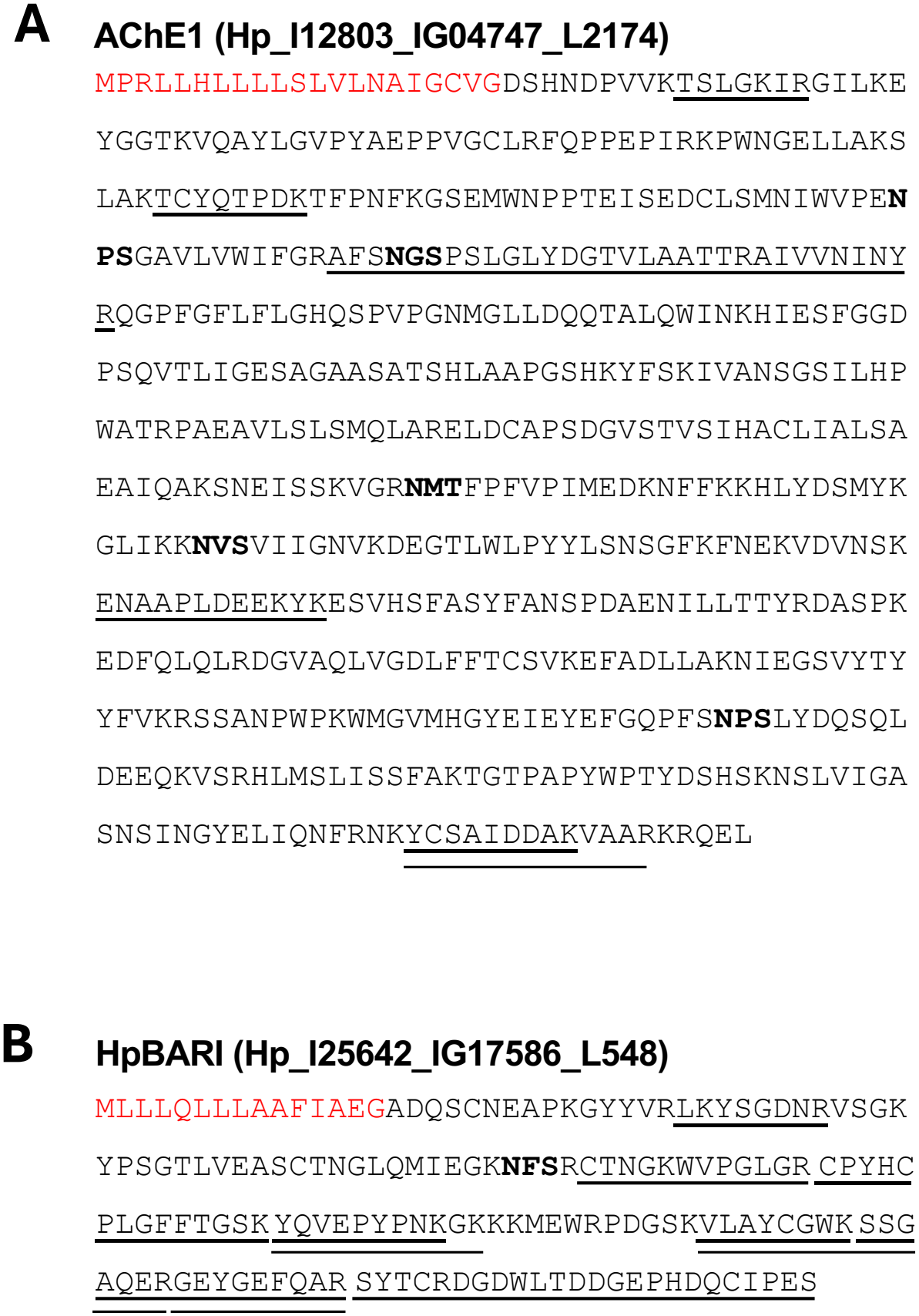
AChE1 (Hp_I12803_IG04747_L2174) (**A**) and HpBARI (Hp_I25642_IG17586_L548) (**B**) amino acid sequences, showing signal peptides (predicted by SignalP – 6.0) in red, potential N-glycosylation sites shown in bold, and peptide sequences identified by mass spectrometry shown as underlines.

